# FcγR2A Glycosylation Interferes with Tumor-Associated Macrophage Antibody-Dependent Cell Phagocytosis

**DOI:** 10.64898/2026.12.09.772689

**Authors:** Robert W Barnes, Sepideh Dolatshahi

**Author notes:** **CORRESPONDING AUTHOR:** Sepideh Dolatshahi.

## Abstract

Monoclonal antibody (mAb) therapy reduces solid tumor burden by blocking key tumor survival pathways and facilitating immune-mediated clearance of tumor cells via Fcγ receptor (FcγR)-bearing effector cells. Macrophages, among the most abundant immune cells in tumor microenvironments (TMEs), are often regarded as immunosuppressive. Despite their high expression of the phagocytosis-mediating receptor FcγR2A, antibody-dependent cellular phagocytosis (ADCP) is not thought to be a major mechanism of mAb anti-tumor response. Previous genome-wide CRISPR screens showed that eliminating global cell sialylation increases macrophage ADCP. Here, we investigate FcγR2A-specific sialylation as a mechanism suppressing macrophage ADCP. Secondary analysis of publicly available datasets revealed that TME-associated cytokines modulate macrophage sialyltransferase expression, complemented by in vitro quantification of surface sialylation in cytokine-stimulated THP-1-derived macrophages. Computational analysis across multiple cancer types revealed increased sialylation pathway activity in tumor-associated macrophages (TAMs) compared with normal tissue-resident macrophages. Enzymatic manipulation of surface sialylation in THP-1-derived and primary human macrophages supported its inhibitory role in ADCP, extending these results to antibody-opsonized tumor cells. Using a novel experimental pipeline combining precisely timed genetic manipulation of FcγR2A with enzymatic glycan engineering, we provide functional evidence that FcγR2A sialylation, rather than overall cell surface sialylation, suppresses ADCP. Macrophages from patients with T cell expansion following immune checkpoint inhibition exhibited increased sialylation pathway activity, accompanied by a heightened ADCP gene expression signature. These findings identify receptor-specific glycosylation as an underappreciated mechanism of TAM regulation, suggesting that selectively modulating FcγR2A sialylation could enhance macrophage-mediated clearance of tumor cells during mAb therapy.

## INTRODUCTION

mAb therapy has emerged as a useful targeted immunotherapy against multiple solid tumors^1–7^. Typical mAb therapies focus on binding between the mAb antigen-binding fragment (Fab) and specific signaling proteins on the tumor to interfere with key signal pathways involved in tumor proliferation^8,9^. However, mAbs also trigger immune cell-mediated tumor elimination through binding between the mAb constant fragment (Fc) and antibody-specific FcγRs to initiate ADCP or antibody-dependent cell cytotoxicity (ADCC)^10–12^. FcγR-expressing innate immune cells, including macrophages, neutrophils, and NK cells, identify mAb-bound cancer cells and perform either ADCC (NK and neutrophils) or ADCP (macrophages) to clear the tumor.

Macrophages are highly plastic immune cells capable of performing a diverse array of inflammatory effector and anti-inflammatory functions. As immune effector cells, they function as professional phagocytes with high FcγR expression capable of phagocytizing antibody-bound objects, and as inflammatory cells through production of inflammatory cytokines and nitric oxide^13,14^. As anti-inflammatory cells, they assist in post-inflammation tissue repair through production of ECM degradation enzymes like MMPs and TIMPs and through the production of Th2 cytokines to suppress further inflammatory immune functions^15^. Environmental context, including cytokine signaling, cell-cell interactions, and metabolic state, shifts macrophage function through a process called polarization, wherein the cell temporarily alters its gene expression toward performing a set of inflammatory or anti-inflammatory functions^16–18^. Solid tumors heavily recruit macrophages to infiltrate the TME, where they account for as much as 50% of the immune cell population^19^. These TAMs are often polarized into a pro-tumor state and contribute significantly to tumor formation, tissue remodeling, vascularization, and immunosuppression^20–22^. Optimization of antibody-immune cell interactions provides a potent means to maximize tumor clearance generated by monoclonal antibody therapy. Trastuzumab, a HER2-targeting mAb, and Rituximab, a CD20-targeting mAb, have been observed to trigger ADCC in breast cancers and B cell cancers, respectively, indicating the potential for these antibodies to generate anti-cancer immune responses from innate immune cells^23–26^. Despite their pro-tumor disposition, TAMs continue to express Fc receptors and thus retain their potential for anti-tumor activity. Multiple studies have demonstrated macrophage ADCP as a potent means of antibody-induced tumor clearance in vitro^27–29^. However, many tumors remain unresponsive to ADCP-inducing mAbs, even when heavily infiltrated by TAMs. Polarization by the tumor microenvironment likely modifies TAM behavior to inhibit ADCP. Counteracting mechanisms by which tumors dampen or prevent TAM ADCP presents a significant opportunity to improve mAb efficacy.

Both mAb Fc chains and FcγRs are glycosylated, and Fc-FcγR binding is highly influenced by the structure of these glycans. Fc chain glycoengineering has significantly increased mAb anti-cancer function. The removal of base fucose from the glycan attached to Asn-297 on the Fc chain of trastuzumab results in a 50-fold increase in ADCC *in vitro*, and has improved patient outcomes^30,31^. The Fc-binding region of all FcγRs contain multiple N-glycans; however, the effect of the structure of these glycans on Fc-FcγR interactions is not known^32^. Previous work has demonstrated that inhibiting N-glycan processing increases the phagocytic capacity of macrophages^33^. Additionally, knocking out genes crucial to generating sialic acid, a glycan subunit added as a terminal addition to glycan chains, greatly increases macrophage ADCP potential^34^. Here, we demonstrate that increased macrophage sialylation contributes to decreased mAb ADCP potential in solid tumors. Using publicly available data, we show that macrophage polarization states driven by common TME cytokines increase macrophage sialylation. We observe an increase in sialylation potential in TAMs, specifically those with higher ADCP and antigen presentation potential. Using a combination of genetic and enzymatic glycan engineering techniques, we provide functional evidence that FcγR2A sialylation dampens macrophage ADCP capacity and demonstrate that enzymatic removal of cell-surface sialic acids can enhance macrophage ADCP. The sum of these data provides a potential means for improving antibody therapy in the solid tumor space through glycan engineering.

## RESULTS

### Cytokine stimulation modulates macrophage expression of sialyltransferases and overall surface protein sialylation

Sialic acid biosynthesis and sialylation-associated genes (**Fig 1A**) were observed by Haney et al^34^ in a whole-genome knockout study to strongly negatively regulate antibody-driven phagocytosis, with 2 of the top 3 strongest negative regulators (NANS (1), SLC25A1 (3)) and 5 of the top 22 strongest regulators (GNE (6), TMEM165 (12),CMAS (22)) playing a primary role in sialylation. Figure 1A depicts five specific genes indicated by this study that code for enzymes, which are mapped on the schematic of pathways leading to protein sialylation^35–37^. Secondary analysis of publicly available gene expression data^38^ (GEO accession: <u>GSE46903</u>) revealed that macrophage polarization and activation states associated with immune cell-derived cytokines drove changes in expression of some sialylation-related genes in primary macrophages (**Fig 1B**). Stimulation regimens associated with anti-inflammatory cytokines, including IL-4 and IL-13, were observed to upregulate expression of N-linked α-2,6-sialyltransferase ST6GAL1, while those associated with acute inflammation were observed to upregulate both O-linked (ST3GAL1) and N-linked (ST3GAL4, ST3GAL6) α-2,3-sialyltransferases and downregulate the α-2,6-sialyltransferase ST6GAL1. It should be noted that IFNγ upregulated both O- and N-linked α-2-3 and N-linked α-2,6-sialyltransferases. B4GALT1, a galactosylating enzyme that adds the β-1,4 galactose residue necessary for sialic acid addition, was upregulated across most conditions, suggesting most polarization conditions may produce glycosylation patterns favorable for sialylation (**Fig 1B**). Conditions replicating chronic inflammation, a condition often associated with the TME, were observed to strongly upregulate ST3GAL1 and downregulate ST6GAL1. Thus, we expect most TME conditions to upregulate either α-2,3- or α-2,6-linked sialylation in resident macrophages.

**Figure 1:**
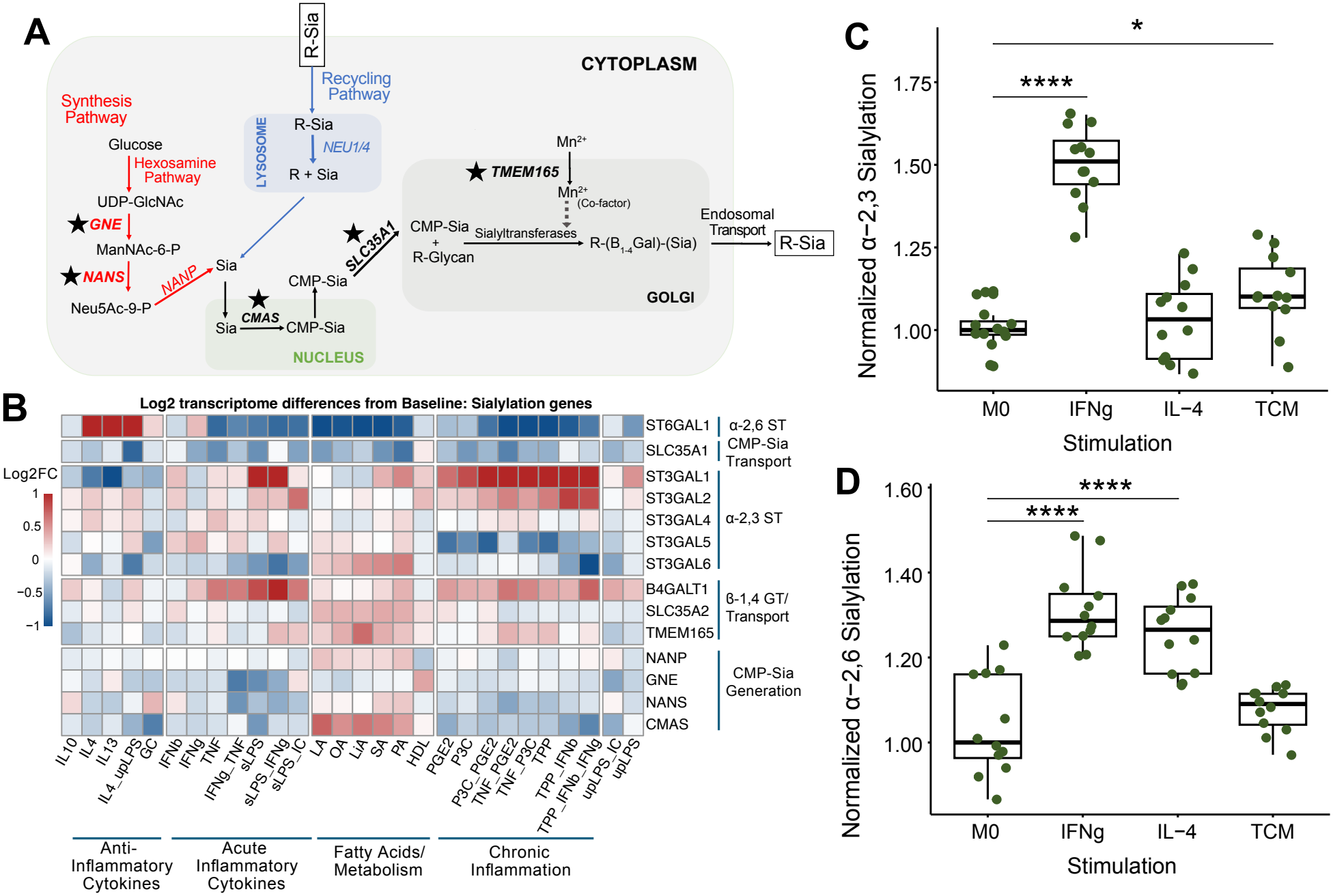
Immune-associated stimulation cues increase macrophage surface sialylation. **A:** A simplified graphical depiction of the pathways involved in sialic acid metabolism. Genes involved in sialic acid generation are shown in red, while genes involved in sialic acid recycling are shown in blue. Asterisks indicate genes identified as significantly affecting ADCP by Haney et. al.^34^ R: protein, Sia: sialic acid, B_1-4_Gal: β-1,4 galactose, Mn^2+^: Manganese ion, CMP: cytidine-5’-monophosphate. **B:** Heatmap showing log2 fold changes in the expression of genes involved in sialic acid generation and addition in primary human monocyte-derived macrophages exposed to 28 different stimulation conditions compared to baseline unstimulated macrophages. Macrophages were generated from peripheral blood monocytes of healthy donors using GM-CSF or M-CSF. Columns represent cues and rows show genes involved in sialylation. upLPS: ultrapure LPS, GC: glucocorticoid, sLPS: standard LPS, IC: Immune complex, LA: lauric acid, OA: oleic acid, LiA: linoleic acid, SA: stearic acid, PA: palmitic acid, HDL: high density lipoprotein, PGE2: prostaglandin E2, P3C: Pam3CSK4, TPP: TNF+PGE2+P3C. Data for this panel were extracted from Xue et. al.^38^ (GEO accession: <u>GSE46903</u>) **C:** Changes in surface α-2,3 linked sialic acid abundance in THP-1-derived macrophages following cytokine stimulation, measured by MAL-I lectin staining and flow cytometry. Fluorescence intensity was normalized to the mean value of the unstimulated M0 group. Groups were compared using the Wilcoxon rank-sum test with Benjamini-Hochberg correction. * = p <0.05, ** = p <0.005, *** = p <0.0005, **** = p <0.00005. **D:** Changes in surface α-2,6 linked sialic acid abundance in THP-1-derived macrophages following cytokine stimulation, measured by SNA lectin staining and flow cytometry. Fluorescence intensity was normalized to the mean value of the unstimulated M0 group. Groups were compared using the Wilcoxon rank-sum test with Benjamini-Hochberg correction. * = p <0.05, ** = p <0.005, *** = p <0.0005, **** = p <0.00005.

Polarization cues associated with a more active immune component, such as those with active CD4 and CD8 T cells generating IL-4 and interferon gamma (IFNγ), are expected to upregulate macrophage sialylation through polarization-induced changes. Changes to sialylation patterns on macrophage surfaces may alter how these cells interact with their environment, and potentially with mAbs. To determine how these cues affect macrophage surface sialylation, we differentiated human-derived THP-1 monocytes into macrophages and stimulated them with IFNγ, IL-4, or tumor conditioned media (TCM) (**Fig 1C, 1D**). TCM exposure was observed to have minimal effect on surface sialic acid presence. IFNγ significantly increased α-2,3- and α-2,6- surface sialic acid presence, while IL-4 significantly increased α-2,6- surface sialic acid presence (**Fig 1D**). These cytokines are commonly produced by active immune cells and may increase macrophage sialylation in the TME.

### Tumor-associated Macrophages Upregulate Sialylation Machinery in Human Tumors

Polarization-driven changes in macrophages residing in the tumor which alter macrophage sialylation patterns may affect how these macrophages interact with antibodies. We analyzed a publicly available pan-cancer myeloid cell dataset containing 354k macrophages aggregated across 17 cancer types extracted from both healthy and tumor tissue to investigate how cell state affects sialylation^39^. We curated a set of genes involved in sialic acid precursor production and glycan processing (**Supplemental Table 1**). Median sialylation score varies by tumor type, with cancers amenable to certain monoclonal antibody treatments, including colorectal (cetuximab), breast (trastuzumab), and melanoma (pembrolizumab, ipilimumab, nivolumab), showing sialylation activity above the global median (**Fig 2A**). A paired patient-level comparison of this sialylation pathway gene set between normal tissue- and tumor-resident macrophages demonstrates that tumor-resident macrophages have a higher sialylation pathway score compared to their matched tissue counterpart (**Fig 2B**). Pathway analysis revealed a general increase in sialylation activity in tumor resident macrophages compared to their normal tissue counterparts across subtypes as defined by the authors of the pan-cancer study. Significant increases in sialylation activity were observed in both inflammatory groups (IFNMac, IFNGMac) and anti-inflammatory groups (MetM2Mac) (**Fig 2C**). Within the macrophage subtypes significantly upregulating the sialylation pathway in tumors, genes involved in sialic acid recycling (*e.g*. NPL, CTSA, NEU1) and sialylation (*e.g*. ST6GAL1, ST3GAL5, ST3GAL6) were most frequently significantly upregulated (**Fig 2D**). The increased expression of ST6GAL1 in these TAM subsets, including inflammatory and M2-like macrophage populations, is consistent with its upregulation following IL-4, IL-13 and IFNγ stimulation in Figure 1B. However, the ST6GAL1 expression is context dependent, with several other stimulation conditions, including those associated with chronic inflammation, resulting in decreased expression. Thus, the elevated ST6GAL1 expression in these TAM subsets likely reflects the combined influence of the tumor microenvironment signals, which cannot be fully captured by in vitro stimulation.

**Figure 2:**
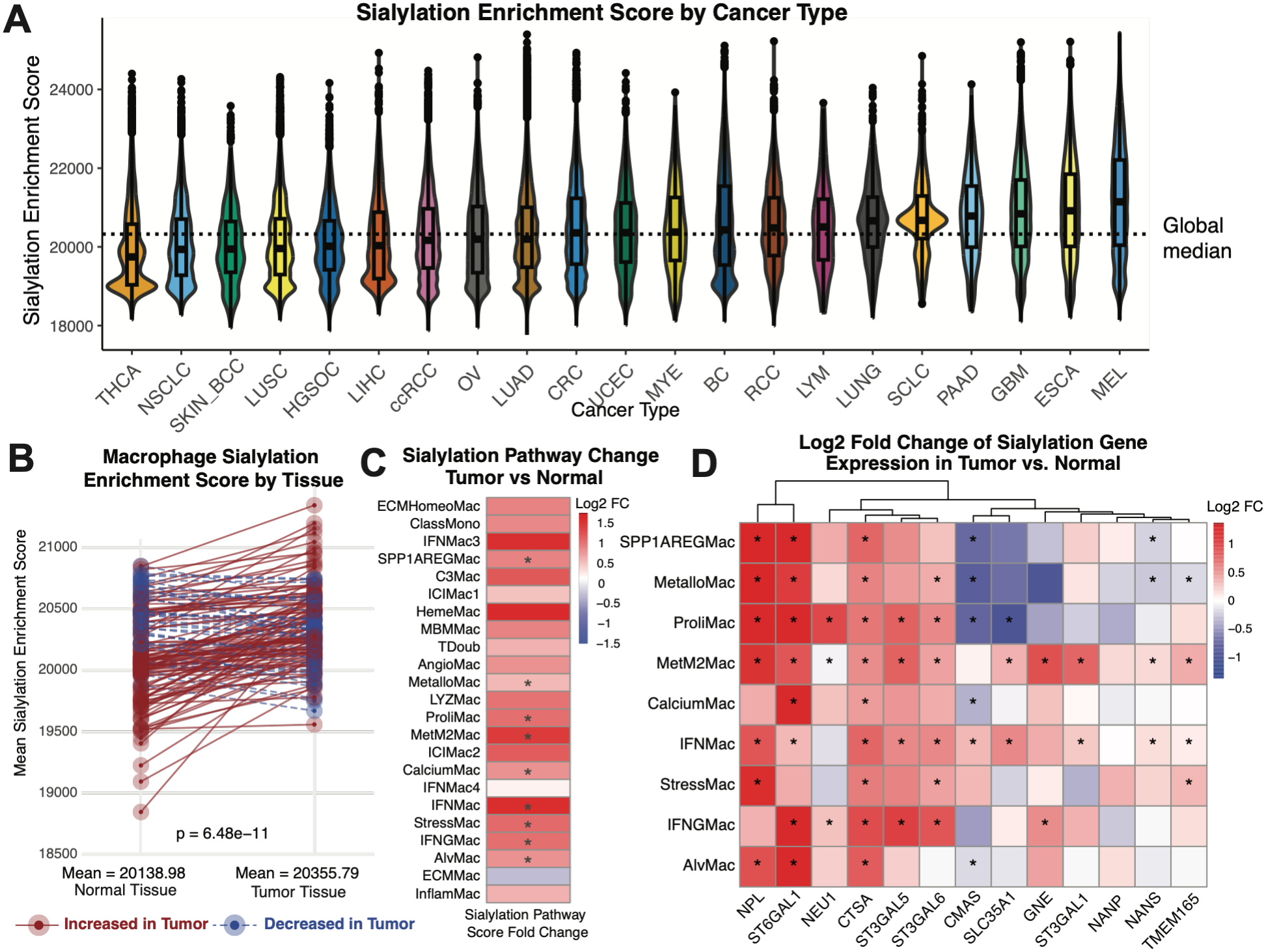
Tumor-associated macrophages exhibit increased sialylation pathway activity across cancer types. All data, including the macrophage subset annotations used in panels C and D, were obtained from the single-cell RNA-seq atlas of macrophages from Coulton et al.^39^ (Zenodo accession: 11222158), comprising 354,086 macrophages across 17 cancer types. **A:** Sialic acid metabolism pathway enrichment score for macrophages stratified by cancer type. **B:** Mean sialic acid metabolism pathway enrichment scores for macrophages in normal and tumor tissues, paired by patient. **C:** Log2 fold changes in sialic acid metabolism pathway scores, calculated by single-cell pathway analysis (SCPA), between tumor and normal tissue resident cells for each macrophage subtype. Asterisks indicate macrophage subtypes with statistically significant differences in pathway activity (p < 0.05), determined using Wilcoxon rank-sum test and Benjamini-Hochberg correction. **D:** Log2 fold change in individual gene expression between tumor and normal tissue resident cells for macrophage subtypes with significantly different pathway activities. Asterisks indicate significantly differently expressed genes (p < 0.05) as determined by Wilcoxon rank-sum test and Benjamini-Hochberg correction.

### Macrophage Sialylation Activity is Higher in Patients with T cell Expansion Following ICI Therapy

The changes in sialylation-related gene expression and surface sialylation observed following IFNγ and IL-4 stimulation (Fig. 1) were consistent with the elevated sialylation pathway activity observed in certain inflammatory and anti-inflammatory TAM populations, including IFNGMac and MetM2Mac subsets (Fig. 2). Because these cytokines can be present in immune-active tumor microenvironments, we hypothesized that macrophage sialylation activity might also be associated with changes in the tumor microenvironment following immune checkpoint inhibitor (ICI) therapy. To investigate this, we analyzed a publicly available single cell RNA-seq dataset containing paired breast cancer biopsies collected before and during anti-PD-1 therapy^40^. Within the dataset, patients were classified according to whether their T cell populations expanded following ICI therapy. Paired analysis revealed that macrophage sialylation activity increased after ICI addition in patients with expanding T cells, whereas no corresponding increase was observed in patients without T cell expansion (**Fig 3A**). Examination of changes in sialylation gene expression before and during ICI therapy shows significant increases in expression of sialyltransferases ST6GAL1, ST3GAL2, ST3GAL3, and ST3GAL5, as well as genes involved in sialic acid generation and transport (**Fig 3B**). A per-cell comparison of Fc-mediated phagocytosis potential and sialylation activity demonstrates a statistically significant positive correlation between expression of genes involved in each (Pearson correlation = 0.42), indicating that macrophages expressing higher levels of genes involved in Fc-mediated phagocytosis also exhibit higher sialylation activity (**Fig 3C**). Thus, macrophages with greater transcriptionally inferred ADCP potential also exhibit increased sialylation pathway activity. We hypothesize that this increased sialylation may act as a functional brake, preventing these macrophages from fully realizing their ADCP potential.

**Figure 3:**
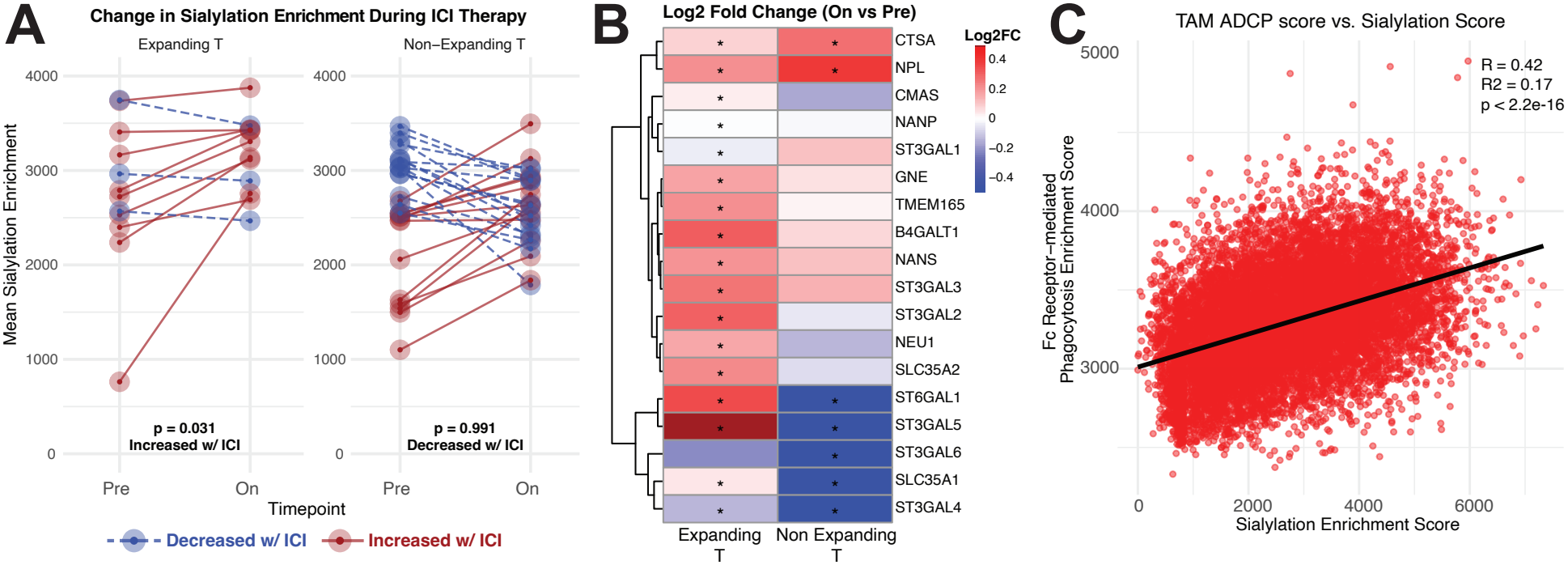
Increased macrophage sialylation activity is associated with T cell expansion following ICI therapy. All data were extracted from the single cell RNA-seq of breast cancer biopsies collected before and during ICI by Bassez et al^40^. **A:** Mean macrophage sialylation pathway enrichment scores before and during ICI therapy, paired by patient. **B:** Log2 fold changes in individual gene expression in macrophages between pre-therapy and on-therapy samples. Asterisks indicate significantly differentially expressed genes (p < 0.05) determined by Wilcoxon rank-sum test and Benjamini-Hochberg correction. **C:** Per-cell comparison of sialic acid metabolism and FcγR-dependent phagocytosis enrichment scores. R indicates Pearson’s correlation coefficient.

### Surface sialylation interferes with macrophage ADCP

Based on our data-driven analysis shown in Figure 3, we hypothesize that sialylation of proteins involved in interaction with the antibody itself contribute to dampened ADCP response. Many proteins are involved in the process of ADCP, including those necessary for antibody Fc binding, signal generation, cytoskeletal rearrangement, endocytosis, and digestion, and thus a change in sialylation may affect multiple components of the ADCP process. To validate that increased sialylation dampens ADCP, we supplemented THP-1 macrophage media with sialylation-boosting precursors including 5 g/L galactose, 166.7 uM sialic acid, and 2 uM MnCl_2_. Galactose supplementation increases β-1,4 galactose presence on glycans, a necessary precursor to sialylation, while additional sialic acid provides the necessary sugar precursor for sialylation. MnCl_2_ supplementation provides Mn^2+^, which is necessary for galactosyltransferase and sialyltransferase activity. Macrophage ADCP capacity was assessed using antibody-conjugated fluorescent beads and quantified as the estimated number of beads per cell. Supplementation strongly dampened macrophage phagocytic potential regardless of polarization scheme (**Fig 4A**). However, supplementation may alter sialylation on both intracellular and extracellular glycoproteins. To determine the effect of surface protein glycosylation, macrophages were incubated with α-2,3-targeting sialidase, α-2,3,6,8-targeting sialidase, and β-1,4-galactosidase and tested for phagocytic potential. Removal of terminal sialic acid residues from cell surfaces increased ADCP (**Fig 4B**), suggesting that sialic acid residues on some surface proteins interfere with ADCP. Removal of terminal galactose residues did not improve ADCP capacity, suggesting that specifically sialic acid presence, rather than glycans in general, interferes with ADCP.

**Figure 4:**
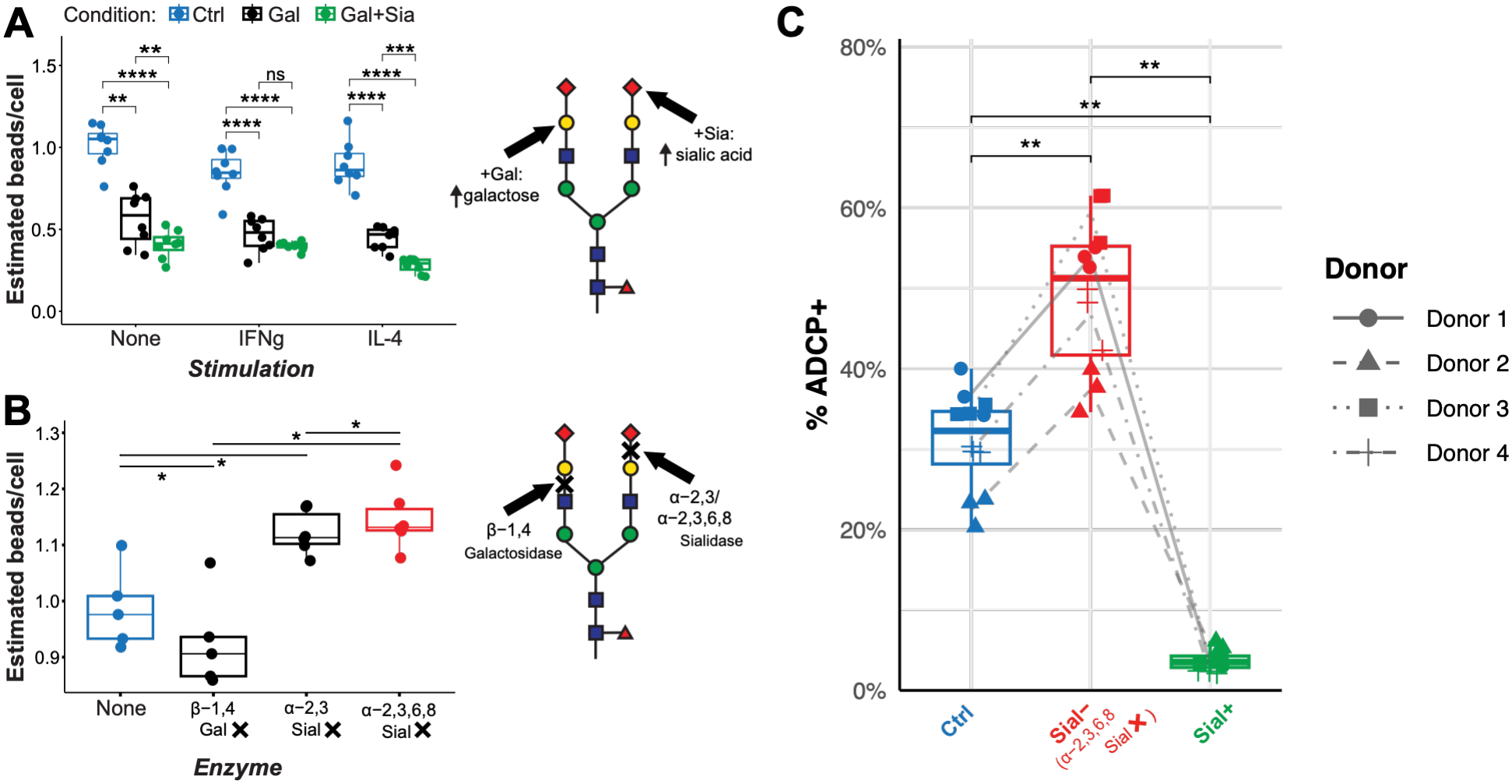
Changes in sialylation modify macrophage ADCP potential. **A:** Phagocytic capacity (estimated beads/cell) of THP-1-derived macrophages either unstimulated (None) or stimulated with IFNγ or IL-4 and supplemented with either 5 g/L galactose + 2 uM Mn^2+^ (Gal) or 5 g/L galactose + 2 uM Mn^2+^ + 166.7 uM sialic acid (Gal+Sia). A Wilcoxon rank-sum test with Benjamini-Hochberg correction was used to compare between groups. * = p <0.05, ** = p <0.005, *** = p <0.0005, **** = p <0.00005. **B:** Phagocytic capacity (estimated beads/cell) of THP-1 derived macrophages either untreated (None) or treated with β-1,4 galactosidase (β-1,4 Gal), α-2,3 neuraminidase (α-2,3 Sial), or α-2,3/6/8 neuraminidase (α-2,3,6,8 Sial). A Wilcoxon rank-sum test with Benjamini-Hochberg correction was used to compare between groups. * = p <0.05, ** = p <0.005, *** = p <0.0005, **** = p <0.00005. **C:** ADCP of cetuximab-opsonized A431 tumor cells by primary human monocyte-derived macrophages from four healthy donors following enzymatic removal of cell surface sialic acid with α-2,3/6/8 Sial (Sial-) or addition of α2,6-linked sialic acids using 1 U/mL ST6GAL1, 0.2 mM CMP-sialic acid, and 2 uM MnCl_2_ (Sial+), relative to untreated controls (Ctrl). ADCP was quantified as the percentage of CD32A-positive macrophages positive for CellTrace Violet-labeled target cells (% ADCP+). Individual symbols represent replicate measurements, with colors indicating treatment conditions and shapes distinguishing donors. Gray lines with donor-specific line types connect donor-level averages across treatment conditions. Boxplots summarize all replicate measurements. Statistical significance was assessed using two-sided paired t-tests on donor-level averages (n = 4 independent donors), with Benjamini-Hochberg correction for multiple comparisons. ** = p≅0.005.

To confirm the relevance of the findings in primary cells and toward antibody-based therapeutics, we tested the phagocytic capacity of PBMC-derived human macrophages after modifying surface sialylation. PBMCs from 4 healthy donors were collected and differentiated into macrophages (M0). Sialic acids were added or removed from surface glycans using sialyltransferases or sialidases, respectively. After treatment, M0s were then challenged with cetuximab-opsonized A431 cells and measured for ADCP frequency (**Fig 4C**). M0s having undergone enzymatic treatment to remove surface sialic acids showed an increase in ADCP frequency across all donors, while those with sialic acids enzymatically added showed a marked decrease in ADCP frequency. A direct comparison of a-2,6 surface sialylation and ADCP shows an inverse relationship between sialylation and phagocytosis (**Supplementary Figure 1**). Thus, we conclude that surface sialylation affects primary monocyte-derived macrophage ADCP potential as well.

### Sialylation of FcγR2A dampens ADCP response

FcγR2A, the primary Fc receptor for macrophage ADCP, contains two N-glycosylation sites within its extracellular Fc-binding region^32^. We hypothesize that the sialic acid residue attached to one or both N-glycans interfered with Fc-FcγR2A interaction, thus dampening ADCP. However, surface proteins are abundantly N-glycosylated, and thus the sialic acid residues interfering with ADCP may reside on one or many other glycoproteins. Additionally, the glycocalyx of a cell surface may contain sialic acid residues, and the increase in sialic acids may produce some steric hindrance that physically prevents Fc chains and FcγR2A from interacting. To determine whether the sialic acid residue on the Fc receptor itself affects ADCP, we developed an experimental pipeline to deconvolve the effect of sialylation of FcγR2A from the sialylation of other surface proteins (**Fig 5**). This pipeline uses a carefully timed combination of enzymatic surface glycan process engineering and genetic engineering techniques to produce THP-1 cell lines with chemically controlled FcγR2A expression and enzymatically controlled surface glycosylation.

**Figure 5:**
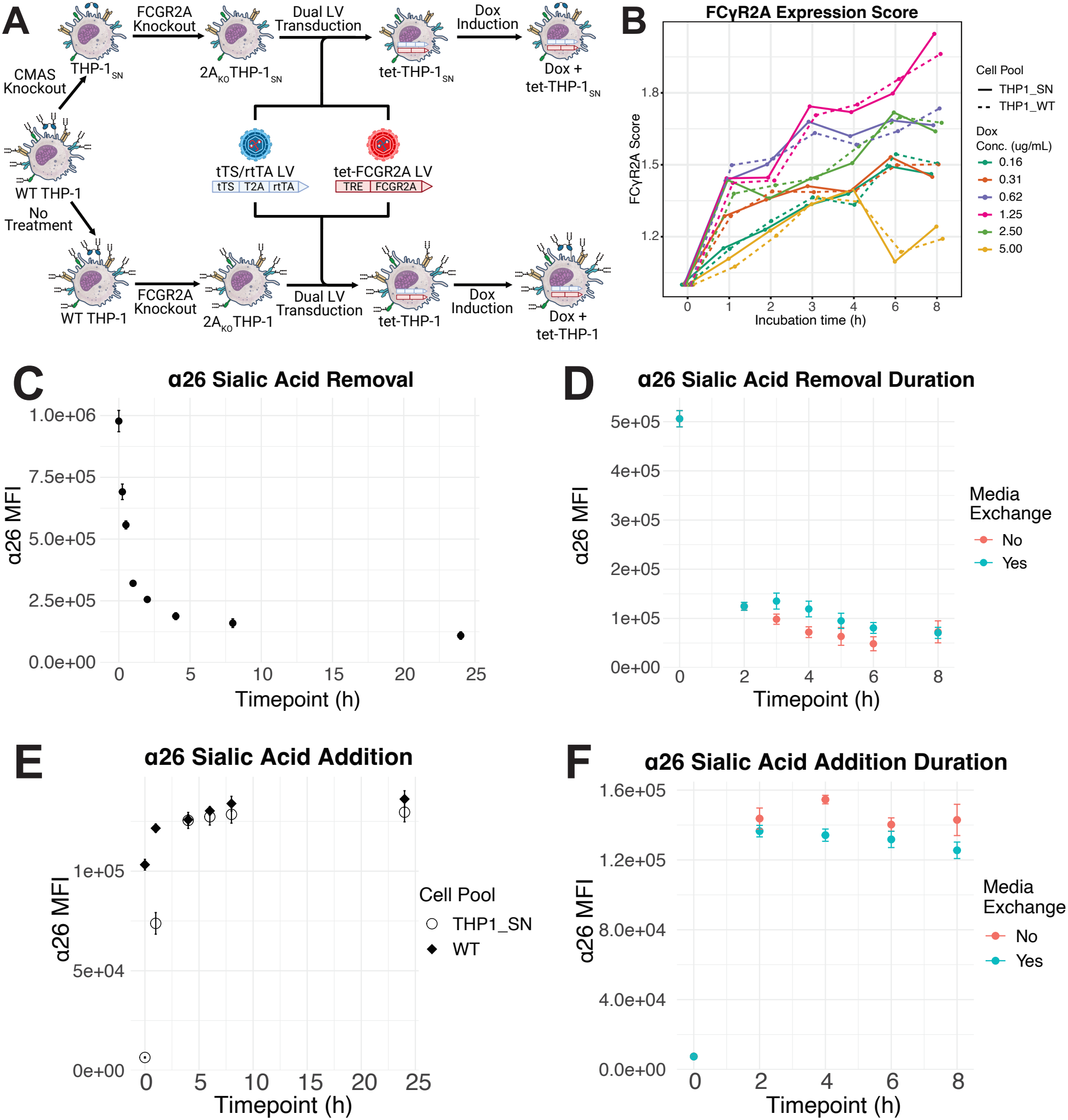
Development of an experimental framework to deconvolve the effect of FcγR2A and surface sialylation on ADCP. **A:** A graphical representation of the experimental steps taken to generate tet-THP-1 and tet-THP-1SN cells. **B:** FcγR2A expression in tet-THP-1 and tet-THP-1SN cells after doxycycline addition. FcγR2A score was calculated as FcγR2A (MFI * %Viability). **C:** Surface α-2,6 sialic acid on THP-1 macrophages treated with α-2,3,6,8 neuraminidase over 24 hours. **D:** Surface α-2,6 sialic acid on THP-1 macrophages after α-2,3,6,8 neuraminidase removal over an 8h period. t=0 h timepoint represents α-2,6 sialic acid MFI before treatment. **E:** Surface α-2,6 sialic acid on THP-1_SN_ macrophages treated with recombinant ST6GAL1 over 24 hours. **F:** Surface α-2,6 sialic acid on THP-1_SN_ macrophages following removal of recombinant ST6GAL1 over an 8-hour period. t=0 h timepoint represents α-2,6 sialic acid MFI before treatment.

CMAS, a key gene in the generation and transport of sialic acid for sialylation, was knocked out using the CRISPR-Cas9 editing system to generate a sialylation-negative THP-1 pool (THP-1_SN_) (**Supplementary Figure 2**). The FCGR2A gene was then knocked out of both wild-type (WT) THP-1 (2A_KO_ THP-1) and THP-1_SN_ (2A_KO_ THP-1_SN_) cells. A tet-controlled FCGR2A gene was introduced to each cell pool using dual lentiviral transduction, generating tet-FcγR2A THP-1 cells and tet-FcγR2A THP-1_SN_ cells. A diagram of this process is shown in **Fig 5A**. When exposed to doxycycline, the majority of cells expressed measurable surface FcγR2A within 8 hours (**Fig 5B**). We next performed a series of protein sialic acid expression dynamics experiments to identify a window within which FcγR2A could be expressed prior to significant changes in surface protein sialylation. Cells from the WT THP-1 pool were incubated with α-2,3,6,8 neuraminidase for 2-12 hours to remove surface sialic acids. Sialic acid removal plateaued after roughly 4 hours, with only mild decreases in sialylation observed out to 24 hours (**Fig 5C**). WT THP-1s were again incubated with α-2,3,6,8 neuraminidase, but underwent a media exchange to remove the enzyme after 2 hours. They were then incubated in fresh media for 2-8 hours. No increase in surface sialylation was detected after enzyme removal up to 8 hours (**Fig 5D**). Cells from the THP-1_SN_ pool were incubated with ST6GAL1, 0.2 mM CMP-Sialic acid, and 2 uM Mn^2+^ for 2-12 hours to add surface sialic acids extracellularly. Sialic acid addition plateaued after 2 hours (**Fig 5E**). We again incubated THP-1_SN_ cells with ST6GAL1, 0.2 mM CMP-Sialic acid, and 2 uM Mn^2+^ for 2 hours, then performed a media exchange and measured sialic acid content for 2 – 8 hours (**Fig 5F**). We observed no significant change in surface sialylation after media exchange. Thus, we observe that a combination of enzymatic treatments and doxycycline-induced gene expression gives us a window to dictate both surface sialylation and FcγR2A expression independently.

Using this experimental pipeline, we generated THP-1 macrophages with either sialylated or unsialylated FcγR2A and sialylated or unsialylated surface proteins, as defined in **Fig 6**. A diagram of the process used to generate each sample is shown in **Fig 6A**, with final conditions detailed in **Fig 6B**. Pairwise comparisons between each cell group were made to determine the contribution of sialic acid residues on FcγR2A glycans and non-FcγR2A cell surface protein glycans to ADCP interference. In both tet-FcγR2A THP-1 and tet-FcγR2A THP-1_SN_ macrophages no significant difference in ADCP capacity was detected between pools with and without sialylated surfaces (**Fig 6C**). A Wilcoxon rank-sum test comparing tet-FcγR2A THP-1 with sialidase-treated WT THP-1 showed no significant differences (p_adj_ = 1). A similar comparison between tet-FcγR2A THP-1 with α-2,6-transfering ST6GAL1-treated tet-FcγR2A THP-1 showed no significant differences as well (p_adj_ = 1). Comparisons between tet-FcγR2A THP-1_SN_ cells showed the same results: both sialidase treatment (p_adj_ = 1) and sialyltransferase treatment (p_adj_ = 1) were not significantly different from untreated cells. However, tet-FcγR2A THP-1_SN_ macrophages were significantly better at phagocytosis than tet-FcγR2A THP-1 macrophages in all cases, including no surface treatment (p_adj_ = 1.5e^-5^), sialidase treatment (p_adj_ = 0.004), and sialyltransferase treatment (p_adj_ = 0.013) (**Fig 6C**). Enzymatic modulation of pre-existing cell-surface sialylation did not significantly alter ADCP within either engineered cell line, while FcγR2A sialylation significantly impacted ADCP. Together, these findings support an inhibitory role for sialic acid residues on FcγR2A itself in macrophage ADCP potential.

**Figure 6:**
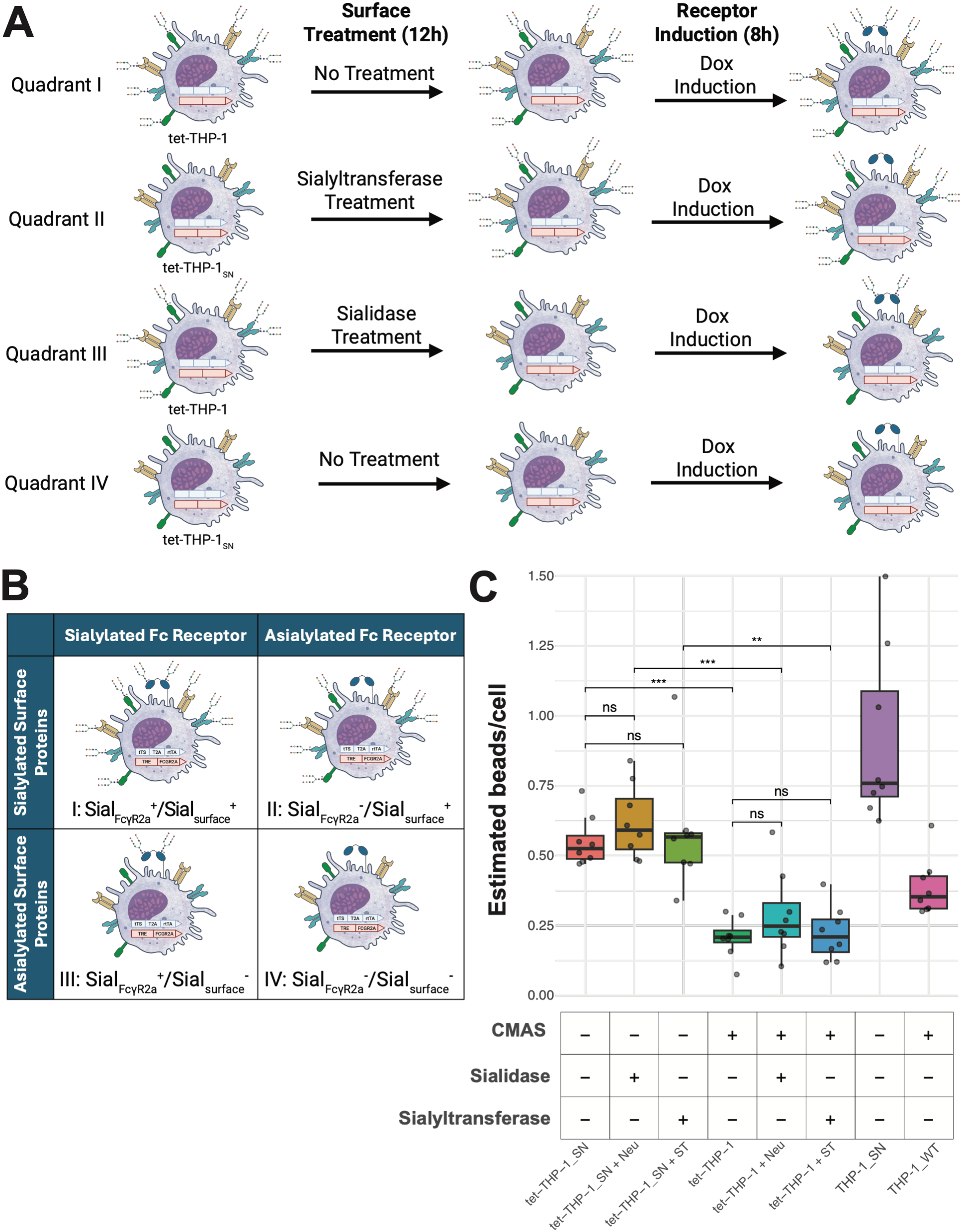
FcγR2A Sialylation Impedes THP-1 Macrophage ADCP. **A:** Experimental steps used to generate THP-1 macrophage FcγR2A and surface sialylation variations. **B:** Final Macrophage surface and FcγR2A sialylation conditions generated in 6A. **C:** ADCP was quantified by flow cytometry as the estimated number of beads per cell, with subtraction of the corresponding FcγR2A-knockout control value to account for nonspecific bead association. Groups were compared using a Wilcoxon rank-sum test with Benjamini-Hochberg correction. * = p <0.05, ** = p <0.005, *** = p <0.0005, **** = p <0.00005.

## DISCUSSION

The significant presence of macrophages in tumors makes macrophage-targeting immunotherapies an extremely appealing approach to generating an anti-tumor immune response. As the predominant immune cell in many tumors, an approach that directs their inflammatory capacity toward tumor cells stands to significantly reduce tumor burden in patients. Additionally, the prevalence of tumor-targeting mAbs used in clinic, and the movement away from xenobiotic mAbs toward fully human mAbs with functional Fc chains, presents a compelling case for maximizing macrophage-mAb interactions whenever possible^41–46^. Here, we demonstrate that addressing Fc receptor sialylation improves macrophage capacity for antibody-driven anti-tumor function.

It is likely that many different environmental cues, many of which a macrophage may experience while residing in a tumor, alter sialylation through polarization. Macrophage sialylation upregulation in the context of inflammatory or anti-inflammatory responses may serve to mitigate overly strong reactions to IgG when encountering antibody-opsonized objects. Addressing macrophage sialylation within a tumor may require unique approaches with wider impacts on the tumor itself. Application of a sialylation-inhibiting treatment may benefit patients receiving mAb therapies, both by downregulating macrophage sialylation and preventing other sialylation-driven inhibitory pathways used by tumors, such as SIGLEC family inhibitory pathways^47–50^. Local application of a sialidase may remove surface sialic acid residues^51,52^. Alternatively, small molecule inhibitors such as peracetylated 3-fluorosialic acids bind to sialyltransferases but are inefficiently added to glycans or released by the transferase, thus inhibiting sialylation in the cell. Preclinical studies have demonstrated the antitumor potential of these compounds, suggesting that pretreatment with sialylation inhibitors may improve macrophage ADCP during mAb therapy^53,54^. Additionally, antibody glycan engineering may improve ADCP. Improvements in mAb-driven macrophage reactions from glycan engineering observed *in vitro* have not translated *in vivo* for macrophages. Designing mAbs with glycan structures with more favorable binding kinetics to sialylated FcγR2A may improve macrophage reaction.

Our investigation has several limitations. We utilized THP-1 monocyte-derived macrophages as a model for human macrophage function. Although widely used, these cells do not fully recapitulate the biology of primary human macrophages. To address this limitation, we performed additional experiments using PBMC-derived macrophages from four independent donors and antibody-opsonized tumor cells. Consistent with our findings in THP-1 cells, enzymatic removal of macrophage surface sialic acids increased ADCP, whereas increasing surface sialylation suppressed ADCP. However, these experiments modified global cell-surface sialylation and were not designed to isolate the contribution of FcγR2A-specific sialylation, which we investigated using our engineered THP-1 model. Additionally, the flow cytometry-based assay used with antibody-opsonized tumor cells does not independently distinguish internalized tumor cells from those associated with the macrophage surface. Although our experimental framework combining genetic and enzymatic manipulation was designed to distinguish the functional contribution of FcγR2A sialylation from that of other cell-surface glycoconjugates, we did not directly characterize FcγR2A glycoforms. Furthermore, other consequences of CMAS knockout cannot be fully excluded. Future studies incorporating site-specific glycoproteomic analysis and targeted mutagenesis will be valuable for identifying the individual FcγR2A glycan structures contributing to ADCP inhibition and informing the development of more selective therapeutic strategies. Additionally, the *in vitro* nature of these studies differs from the conditions experienced by TAMs in the TME. TAMs experience an array of incoming signals from cytokines and cell-cell interactions that may alter their capacity for sialylation and ADCP. Additionally, TAMs often exist in hypoxic and nutrient-starved environments, which will likely affect their sialylation and ADCP behaviors. While we believe these findings are relevant for any treatment aiming to elicit macrophage ADCP, steps can be taken to create more similar environments to strengthen the validity of these findings.

Our transcriptomic analyses also revealed an association between macrophage sialylation-related gene expression and T-cell expansion following immune checkpoint inhibition. Although our cytokine stimulation experiments demonstrate that IL-4 and IFNγ can increase macrophage surface sialylation, these findings do not establish that activated T cells directly drive macrophage sialylation in tumors. Other signals within the tumor microenvironment may contribute to the observed changes.

It should be noted that macrophages have been observed to enter an immunosuppressive state after performing ADCP^55^. Notably, macrophages increase their expression of immunosuppressive cytokines, such as IL-10, and checkpoint inhibitory ligands like PD-L1 after performing ADCP. While these shifts are temporary, an increase in macrophage ADCP may result in dampened immune responses from other anti-cancer cells, such as T cells. Any therapeutic application meant to elicit strong macrophage ADCP should also consider combination treatments meant to address these inhibitory responses. Co-application of a checkpoint inhibitor may prevent a decreased inflammatory response from T cells, thus generating a more robust immune response.

While this study provides compelling evidence that the sialic acid residue on FcγR2A interferes with ADCP, the mechanism by which this interference occurs is still unknown. Surface plasmon resonance studies investigating Fc receptor glycosylation and its impact on antibody binding demonstrated that glycan structure on FcγR2A did not significantly affect binding kinetics^56^. This study included sialylated glycans. While this study did not observe ADCP or Fc receptors anchored in cell membranes, it may indicate that the mechanism by which sialylation interferes with ADCP does not include the antibody itself. A previous study of neutrophil-antibody interactions observed that, when FcγR2A is sialylated, CD11b binds to its glycans, preventing Fc-FcγR2A interaction^57^. The heavy presence of CD11b on macrophages makes this interaction a strong candidate for the mechanism of interference. Further studies incorporating functional blockade and molecular proximity assays will be valuable for determining the contribution of CD11b-FcγR2A interactions and identifying other potential mechanisms of sialylation-mediated ADCP regulation.

Our data provide compelling evidence that glycosylation of immune cell proteins significantly influences the efficacy of immunotherapies. Considering the state of immune cells within the TME, rather than assuming their behavior matches that observed in *in vitro* studies, can provide avenues for greatly improving the efficacy of immunotherapies.

## MATERIALS AND METHODS

### Macrophage polarization microarray data analysis

Microarray gene expression data from macrophages exposed to 28 different polarization regimes were extracted from Xue et al^38^. Transcript expression of genes relevant to sialic acid generation, transport, recycling, and addition to the glycan were subset from the larger dataset. Log2 fold change between each polarization regime and unpolarized macrophages was calculated to determine the change in expression for each gene driven by the cues within each polarization regime.

### Single cell RNA-seq analysis of Normal and Tumor Macrophages

Two publicly available datasets containing macrophages from cancer patient biopsies were used to analyze macrophage behavior. For the pan-cancer analysis, log-normalized single cell RNA-seq counts of 354,086 normal and tumor tissue macrophages from 17 different cancer types were extracted from Coulton et al^39^ (Zenodo accession: 11222158) and used to generate a single Seurat object using the Seurat 5.0 R package^58^. Using the predefined labels provided by the authors, the dataset was subset to contain only cells resident in tumor or normal tissue. Each object was further filtered to remove cells with < 500 features or > 6000 features, as well as those with < 1% or > 25% mitochondrial DNA. Counts within each object were normalized and the 2000 most variable features were identified. Harmony integration was performed to correct study-to-study batch effects. The RunHarmony function was used to mitigate batch effects across cells from separate studies. Pathway analysis and single cell gene set enrichment analysis (ssGSEA) were performed using normalized counts as described below.

### Breast cancer myeloid Single cell data analysis

Single-cell RNA-seq counts were extracted from Bassez et al^40^ and used to create a Seurat object using the Seurat 5.0 R package. Using the predefined labels provided by the authors, each object was subset to contain only myeloid cells. Each object was further filtered to remove cells with < 500 features or > 6000 features, as well as those with < 1% or > 25% mitochondrial DNA. Counts within each object were normalized and the 2000 most variable features were identified. Single-cell gene set enrichment analysis (ssGSEA) was performed as described below using normalized counts to generate sialic acid metabolism and Fc-mediated phagocytosis enrichment scores for each cell. ssGSEA scores were used to compare macrophage sialylation activity before and during ICI treatment, as well as compare FC-mediated phagocytosis activity to sialylation activity.

### Gene Pathway Analyses

Two separate pathway analysis tools were utilized. Grouped pathway analysis in Figure 2 was performed using the Single Cell Pathway Analysis (SCPA) R package^59^. Single cell gene set enrichment analysis (ssGSEA) in Figures 2 and 3 was performed using the escape R package^60^. ssGSEA scores were used to compare normal and tumor tissue sialylation activity, compare pre- and on-therapy patients, and make inter-cancer comparisons. Pathway scores generated by SCPA were used to identify cell types with significant changes in sialylation activity when compared within tumor and normal tissue.

### Flow cytometry analysis of cell surface glycosylation

To quantify the presence of α-2,3 and α-2,6 sialic acids on THP-1 cell surfaces, THP-1 macrophages were washed with ice-cold PBS, trypsinized, washed in cRPMI, and resuspended in ice-cold PBS. Cells were stained with Hank’s balanced saline solution (HBSS) (Millipore Sigma Cat #55037C) containing PE-conjugated MAL-I lectin (Vector Laboratories, RRID: AB_2336566) and/or Cy5-conjugated SNA lectin (Vector Laboratories, RRID: AB_2336717), which bind to α-2,3 and α-2,6 linked sialic acids, respectively. After incubation, cells were washed 2x with ice-cold PBS, fixed in PBS +1% paraformaldehyde (PFA), and resuspended in PBS+2% Normal Goat serum until analysis by flow cytometry.

### THP-1 stimulation analysis

THP-1 monocytic cell line (RRID: CVCL_0006) were differentiated into macrophages by culture in cRPMI (RPMI-1640 (Gibco Cat #11875093) + 10% FBS (Gibco Cat #A56708-01), 1% Penicillin/Streptomycin (Gibco Cat #15140122), 55 uM beta-mercaptoethanol (Gibco Cat #21985-023)) + 50 ng/mL PMA for 24h. After 24h, media was removed and cells were washed in cRPMI, then further cultured in cRPMI for 72h to reach a rest state. Cells were stimulated in either cRPMI + 50 ng/mL IFNγ (PeproTech Cat #300-02-100UG), UniProt: P01579) or cRPMI + 20 ng/mL IL4 (PeproTech Cat #200-04-20UG, UniProt: P05112) or cultured in a 1:1 mix of tumor conditioned media and cRPMI for 24h. After 24h, cell surface α-2,3 and α-2,6 sialic acid presence were measured by flow cytometry as described above and compared to resting conditions.

### THP-1 cell surface modulation

To modify cell surface sialic acid presence, media manipulation and sialidases or sialyltransferases were used to add and remove sialic acids. Total sialylation in THP-1 cells was increased by supplementing media with 5 g/L galactose (VWR Cat #0637-500G), 166.7 uM sialic acid (Millipore Sigma Cat #D9050), and 2 uM MnCl_2_ (Ward’s Science Cat #470301-706). Surface sialic acid was increased by supplementing media with 0.2 mM CMP-sialic acid (Millipore Sigma Cat #233264), 1 U/mL ST6GAL1 (R&D Systems Cat #7620-GT, UniProt: P15907), and 2 uM MnCl_2_ for 12 hours. Surface sialic acid was removed by supplementing media with 100 U/mL a2-3,6,8 sialidase (NEB Cat #P0720) for 12 hours. The effectiveness and temporal dynamics of enzymatic modulation of cell-surface sialylation were assessed by flow cytometry (Figures 5C–F).

### THP-1 phagocytosis assay

Anti-HER2-conjugated fluorescent beads were used as surrogate targets for ADCP. Briefly, 2.0 um-diameter blue-fluorescing carboxylate-modified polystyrene Fluospheres (Invitrogen Cat. #F8824) were conjugated to an anti-HER2 antibody according to the manufacturer’s protocol. Beads were resuspended in cRPMI and immediately added to wells containing THP-1 macrophages at a concentration of 5 beads/cell. Immediately after addition, plates were briefly centrifuged at 50xg for 30 seconds to move beads to the well surface. Plates were incubated for 2h at 37°C, washed in media to remove unphagocytosed beads, and analyzed by flow cytometry to quantify bead uptake.

Bead uptake per cell was estimated by multiplying the fraction of bead-positive macrophages by the median fluorescence intensity (MFI) of the bead-positive population, corrected for cellular autofluorescence and normalized to the fluorescence intensity of a single bead. The fluorescence contribution of a single bead was estimated from the difference in fluorescence intensity between successive peaks in the macrophage fluorescence distribution, corresponding to incremental numbers of cell-associated beads.

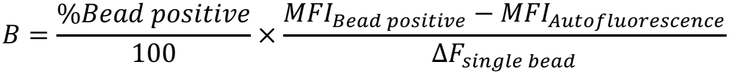

The corresponding value from either a negative control sample treated with 10 μM cytochalasin D (Figure 4) or with FcγR2A knocked out (Figure 6) was subtracted to account for non-specific bead association.

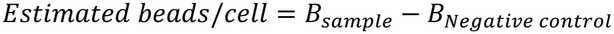

The resulting estimated bead uptake per cell was used as a measure of ADCP capacity.

### CMAS KO THP-1 generation

To generate sialylation-negative cells, CRISPR-Cas9 system was used to knock out CMAS in WT THP-1 cells. A CMAS-targeting short guide RNA (Integrated DNA Technologies) (sgRNA) was conjugated with Cas9 ribonucleoprotein (Integrated DNA Technologies, Cat #1081058) and inserted into THP-1 monocytes using electroporation. Information regarding CMAS sgRNA can be found in **Supplementary Table 2**. Edited cells were grown for 7 days, then sorted as single cells into a 96 well plate. Monocultures were grown until sufficient density was reached, and PCR was performed around the cut site for each culture. TIDE analysis was used to confirm successfully edited monoculture populations. Populations were stained with CY5 conjugated SNA, an a2-6 sialic acid binding lectin, and measured for fluorescence using flow cytometry for validation. Monocultures showing no detectable sialic acid presence were further passaged and used as unsialylated cells for further testing.

### Tet-FcγR2A THP-1 generation

The Tet-ON gene expression system provides chemically inducible control over a gene of interest^61^. To generate tet-FcγR2A THP-1 monocytes (tet-THP-1), CRISPR-Cas9 system was used to knock out the FCGR2A gene in WT and CMAS-KO THP-1 cells. A FCGR2A-targeting sgRNA (Integrated DNA Technologies) was conjugated with Cas9 ribonucleoprotein and inserted into WT and CMAS-KO THP-1 monocytes using electroporation. Information regarding FCGR2A sgRNA can be found in **Supplementary Table 2**. Cells from each pool were stained with PE-conjugated anti-FcγR2A antibody (Biolegend, RRID: AB_2904394) and sorted by FACS to isolate FcγR2A-negative cells. Each FcγR2A negative pool was cultured and transfected with a dual-vector tet-FcγR2A Lentiviral (LV) system purchased from VectorBuilder. Information regarding LV composition can be found in **Supplementary Tables 3 and 4**. Briefly, THP-1 cells were plated in 24 well plates at 5e5 vc/well. An LV vector containing a puromycin resistance gene and the tet-activating (ta) and tet-silencing (ts) units (VectorBuilder Cat #VB250429-1434dbw) was introduced at 1 – 10 LV/cell. Simultaneously, an LV vector containing a hygromycin resistance gene and the tet-FcγR2A construct (VectorBuilder Cat #VB250429-1437bmu) were introduced at 1 – 10 LV/cell. 2 ug/mL polybrene (VectorBuilder) was added to media and the cells + LV were spinoculated at 1000xg for 1h to facilitate viral entry into cells. After spinoculation, cells were resuspended and incubated for 48h before a media exchange was performed to remove excess LV and cells were resuspended in selection media containing both hygromycin (Gibco Cat #10687010) and puromycin (Gibco Cat #A11138-03). Media was exchanged every 2 days. After 7 days, cells were resuspended in doxycycline-free cRPMI-1640 (cRPMI produced with dox-free FBS (Gibco Cat #A47363-01)) for further use.

### Variable THP-1 Sialylation ADCP assay

To identify the location of sialylation most crucial to ADCP interference, combined enzymatic engineering techniques were used to manipulate the surface of CMAS KO or WT tet-THP-1 macrophages. WT and CMAS KO tet-THP-1 monocytes were seeded in 96 well plates at 4e4 vc/well in dox-free cRPMI + 50 ng/mL PMA to differentiate into tet-THP-1 macrophages. After 24 h, media was removed and cells were washed 1x in cRPMI, then further cultured for 3 days in dox-free cRPMI. After this rest period, cell surface glycans were engineered by either enzymatically adding or removing sialic acids, as described previously. After a 4 h enzymatic treatment, media was again exchanged and replaced with dox-free cRPMI1640 + 1 ug/mL doxycycline to activate FCGR2A expression. After 4h incubation, 4e5 anti-HER2-conjugated fluorescent beads were added to each well, and plates were centrifuged for 30 seconds at 50xg to bring beads to the well surface and in contact with cells. Cells and beads were incubated together for 2h before being processed by flow cytometry.

### PBMC-derived Macrophage generation

De-identified PBMCs were obtained from excess blood samples collected from healthy human donors under a University of Virginia Institutional Review Board (IRB)-approved research protocol (IRB # HSR210420). De-identified samples were used in the present study. PBMCs were frozen at 3.0E6 vc/mL in FBS + 10% DMSO. PBMCs were thawed, suspended in cRPMI, centrifuged to pellet, and resuspended in cRPMI + 50 ng/mL M-CSF for 24 h in 6 well plates to allow monocytes to adhere to the surface. After 24 h, supernatant was removed and replaced with fresh cRPMI + 50 ng/mL M-CSF. Cells were allowed to differentiate for 7 days, with media replaced every 2 days. Cells were then trypsinized and seeded in 24 well plates at 100000 vc/mL. Cells were cultured for 3 days before performing the coculture ADCP assay.

### PBMC-tumor cell ADCP assay

Prior to coculture, M0 macrophage surfaces were treated enzymatically to add or remove sialic acids as described previously. Macrophages were then washed with cRPMI to remove excess enzyme. A431 target cells were stained with CellTrace Violet (CTV), thoroughly washed, and opsonized with 2 ug/mL cetuximab. Target cells were added to macrophage wells at a 3:1 target-to-macrophage ratio, and cocultures were incubated for 2 h at 37°C. Cocultures were then stained for CD32A and α 2,6 sialic acids and analyzed by flow cytometry. Following a previously published flow cytometry-based approach^62^, macrophages were identified by CD32A, and ADCP-positive macrophages were operationally defined as CD32A+CTV+ events. The frequency of ADCP-positive macrophages (%ADCP^+^) was calculated as the percentage of CD32A^+^ events that were also positive for CTV: 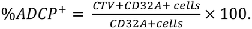

## LIST OF ABBREVIATIONS

mAb: Monoclonal antibody
Fab: antigen-binding fragment
Fc: constant fragment
ADCP: antibody-dependent cell phagocytosis
ADCC: antibody-dependent cell cytotoxicity
NK: Natural Killer cell
FcγR: Fc gamma Receptor
TME: tumor microenvironment
TAM: tumor-associated macrophage
RNA-seq: RNA sequencing
GSEA: gene set enrichment analysis
UMAP: uniform manifold approximation and projection
ICI: immune checkpoint inhibitor

## AUTHORS’ CONTRIBUTIONS

RWB and SD were responsible for the conceptualization of the project and methodologies and writing and editing the manuscript. RWB performed all the experiments and data analysis with input and supervision from SD. SD provided supervision and was responsible for funding acquisition. All authors read, edited and approved the final version of the manuscript.

## ACKNOWLEDGEMENTS AND FUNDING SOURCES

The authors would like to acknowledge funding sources American Cancer Society, Institutional Research Grant #81-001-30-IRG (12/20/2020 - 12/19/2021) and NIH NCI U54 CA274499 and the University of Virginia Farrow Fellowship. The data for this manuscript were generated in the University of Virginia Flow Cytometry Core Facility (RRid:SCR_017829) as well as the University of Virginia Genome Engineering Shared Resource and is partially supported by the NCI Grant (P30-CA044579). We thank Mr. Brian Ruis for his guidance and assistance in generating our knockout THP-1 cell lines and Dr. Brent French for his guidance on knockout design and validation.

## DATA SHARING PLANS

Flow cytometry data were generated to measure surface sialylation, FcγR2A expression, bead-based ADCP in THP-1-derived macrophages, and tumor cell-based ADCP in primary human macrophages. Quantitative flow cytometry data are provided as a supplementary data table. Code used to generate Figures 2 and 3 is available on GitHub (https://github.com/Dolatshahi-Lab/Macrophage_Sialylation).

