## Supplemental Figures and Tables for "FcγR2A Glycosylation Interferes with Tumor-Associated Macrophage Antibody-Dependent Cell Phagocytosis"

**Supplemental Figure 1:** Surface sialic acid content of PBMC-derived macrophages is negatively correlated with their phagocytic capacity

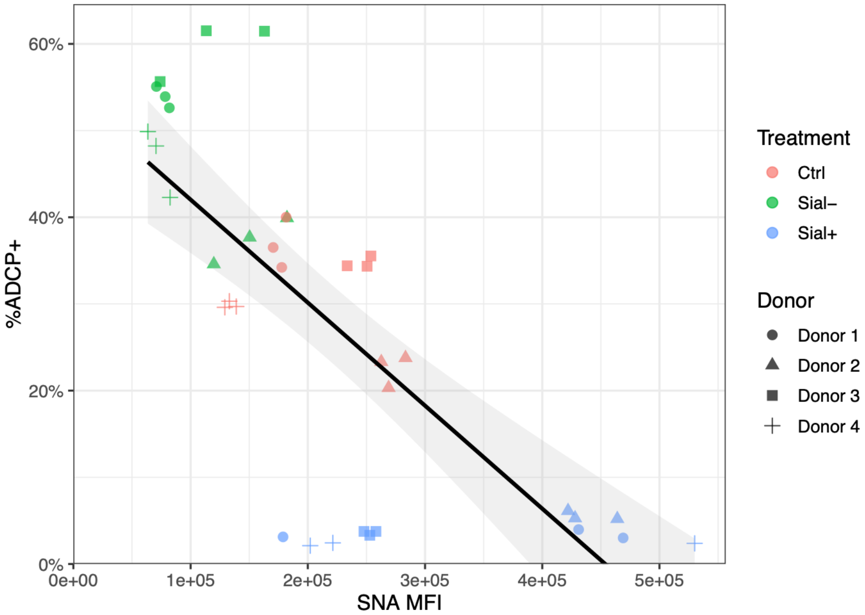



PBMC-derived macrophages were challenged with CellTrace Violet-dyed CTX-opsonized A431 cells for 2 hrs. Macrophages were analyzed by flow cytometry for ADCP and surface sialic acid content. An inverse relationship was observed between macrophage ADCP frequency (%ADCP+) and surface sialic acid stain intensity (SNA MFI).

### **Supplemental Figure 2:** CMAS Knockout confirmation

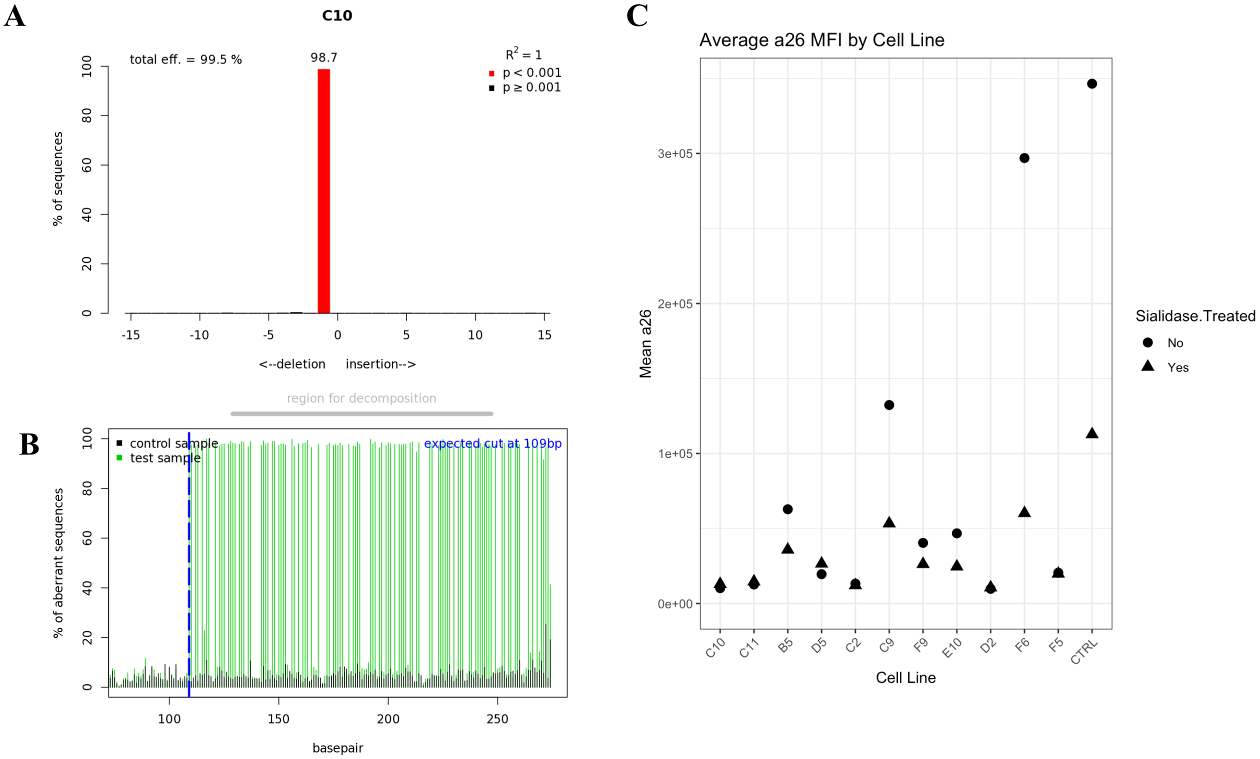



A: Indel spectrum plot generated by TIDE analysis. Monoclonal population C10, which was selected as the THP-1 SN population for further experiments, demonstrated 99.5% KO efficiency, with 98.7% of sequences measured showing identical indel at the cut site.

B: Abberant spectrum plot generated by TIDE analysis. Sample sequences (green) were overwhelmingly different from the control sequence (black) downstream of the cut site (blue line).

C: Average a-2,6 sialic acid MFI measured for select monoclonal populations after sorting. Samples treated with (triangle) and without (circle) a sialidase to identify populations still containing surface sialic acids. Samples with low MFI and which were not impacted by the sialidase were considered for future experiments. Sample C10 was selected due to its low MFI and the lack of MFI change detected by sialidase.

**Supplementary Table 1**: Sialic acid production and processing gene set

| Gene | Role |
| --- | --- |
| ST3GAL1 | a2,3-linked Sialyltransferase |
| ST3GAL2 | a2,3-linked Sialyltransferase |
| ST3GAL3 | a2,3-linked Sialyltransferase |
| ST3GAL4 | a2,3-linked Sialyltransferase |
| ST3GAL5 | a2,3-linked Sialyltransferase |
| ST3GAL6 | a2,3-linked Sialyltransferase |
| ST6GAL1 | a2,6-linked Sialyltransferase |
| ST6GAL2 | a2,6-linked Sialyltransferase |
| B4GALT1 | B1,4 Galactosyltransferase |
| SLC35A1 | CMP-Neu5Ac Golgi transport |
| SLC35A2 | UDP-Galactose Golgi transport |
| NANP | Sialic acid synthesis |
| GNE | Sialic acid synthesis |
| NANS | Sialic acid synthesis |
| CMAS | CMP-Neu5Ac synthetase |
| TMEM165 | Golgi ion homeostasis |
| NEU1 | Sialic acid recycling |
| NPL | Sialic acid recycling |

**Supplementary Table 2**: sgRNA sequences

| Knockout Target | Sequence | Target |
| --- | --- | --- |
| CMAS | CTGCAGCGCAACTCTCGCGG | chr12: 22046381-22046404 |
| FCGR2A | ATGTATGTCCCAGAAACCTG | chr1:161505496-161505518 |

**Supplementary Table 3**: tet-FCGR2A Lentiviral Vector composition

| Name | Position | Size (bp) | Description |
|---|---|---|---|
| CMV promoter | 1-581 | 581 | Human cytomegalovirus immediate early enhancer/promoter |
| 5' LTR-ΔU3 | 582-762 | 181 | Truncated HIV-1 5' long terminal repeat |
| Ψ | 873-917 | 45 | HIV-1 packaging signal |
| RRE | 1427-1660 | 234 | HIV-1 Rev response element |
| cPPT | 2152-2268 | 117 | Central polypurine tract |
| TRE | 2336-3577 | 424 | Tetracycline-responsive element promoter (2nd generation) |
| Kozak | 3602-3607 | 6 | Kozak translation initiation sequence |
| hFCGR2A [NM_001136219.3] | 2790-3743 | 954 | FCGR2A gene sequence |
| WPRE | 3782-4379 | 598 | Woodchuck hepatitis virus posttranscriptional regulatory element |
| mPGK promoter | 4398-4908 | 511 | Mouse phosphoglycerate kinase 1 promoter |
| Hygro | 4921-5946 | 1026 | Hygromycin resistance gene |
| 3' LTR-ΔU3 | 6017-6251 | 235 | Truncated HIV-1 3' long terminal repeat |
| SV40 early pA | 6324-6458 | 135 | Simian virus 40 early polyadenylation signal |
| Ampicillin | 7412-8272 | 861 | Ampicilin resistance gene |
| pUC ori | 8443-9031 | 589 | pUC origin of replication |
| Vector | 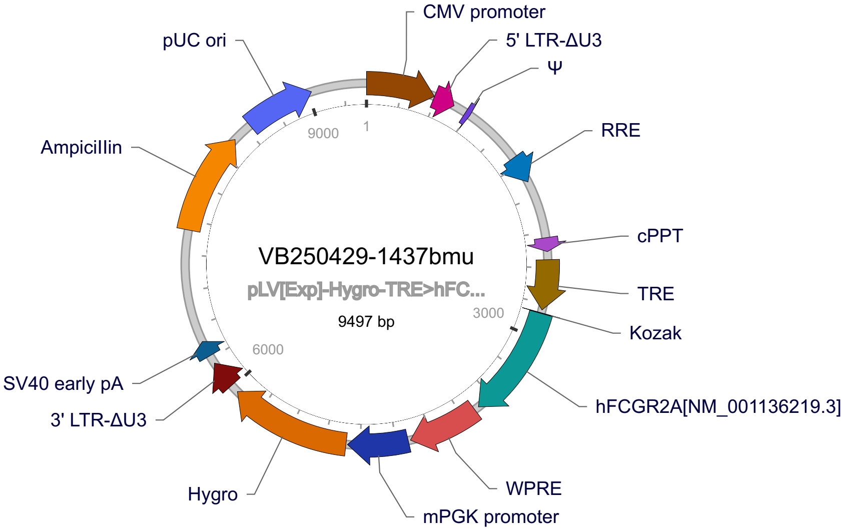 | | |

**Supplementary Table 4**: tTS/rtTA Lentiviral Vector composition

| Name | Position | Size (bp) | Description |
|---|---|---|---|
| CMV promoter | 1-581 | 581 | Human cytomegalovirus immediate early enhancer/promoter |
| 5' LTR-ΔU3 | 582-762 | 181 | Truncated HIV-1 5' long terminal repeat |
| Ψ | 873-917 | 45 | HIV-1 packaging signal |
| RRE | 1427-1660 | 234 | HIV-1 Rev response element |
| cPPT | 2152-2268 | 117 | Central polypurine tract |
| CMV+intron | 2336-3577 | 1242 | Human cytomegalovirus immediate early enhancer/promoter fused with the splicing signal from the human beta-globin intron 2 |
| Kozak | 3602-3607 | 6 | Kozak translation initiation sequence |
| tTS/rtTA | 3608-5263 | 1656 | tTS and rtTA_M2 linked by T2A |
| WPRE | 5302-5899 | 598 | Woodchuck hepatitis virus posttranscriptional regulatory element |
| mPGK promoter | 5918-6428 | 511 | Mouse phosphoglycerate kinase 1 promoter |
| Puro | 6441-7040 | 600 | Puromycin resistance gene |
| 3' LTR-ΔU3 | 7111-7345 | 235 | Truncated HIV-1 3' long terminal repeat |
| SV40 early pA | 7418-7552 | 135 | Simian virus 40 early polyadenylation signal |
| Ampicillin | 8506-9366 | 861 | Ampicilin resistance gene |
| pUC ori | 9537-10125 | 589 | pUC origin of replication |
| Vector | 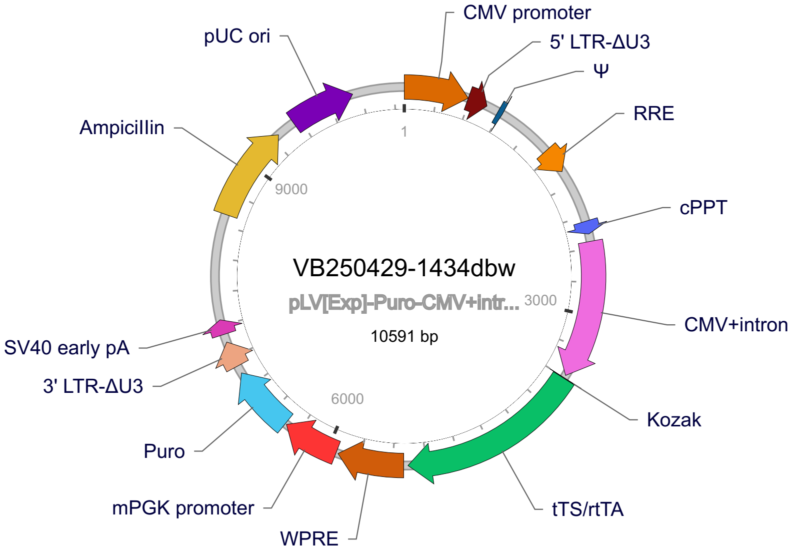 | | |
